# Genomic hallucinations are largely absent in frontier large language models

**DOI:** 10.64898/2026.11.28.769894

**Authors:** Ruslan Rust

**Affiliations:** Zilkha Neurogenetic Institute, Department of Physiology and Neuroscience, Keck School of Medicine, University of Southern California, Los Angeles, CA, USA

## Abstract

Large language models (LLMs) are increasingly used in genomic research, but early benchmarks showed that they often give plausible but false answers to basic genomics questions. Such benchmarks are usually run once, while models change within months. Here, we re-tested the 450 GeneTuring questions from 2023 on 24 LLMs released between June 2023 and November 2026, without web search or tools. Confident wrong answers declined from 46% for the earliest model (GPT-3.5 Turbo, released in June 2023) to as low as 0.2% in the eight frontier models released since July 2026, mainly because these models answered "I don’t know" to questions that require a database lookup. When required to answer these questions, frontier models answered only 8.5% of them correctly. New questions from NCBI gave similar results. Claude Opus 5.5 reached the highest score of all models (49%, compared with 23% for GPT-3.5 Turbo), converted 98% of Ensembl IDs to gene symbols and placed all well-studied genes on the correct strand, while Gemini 4 Carbon gave the fewest confident wrong answers (0.2%). On 240 new questions, frontier models answered up to 87% correctly (GPT-6.1 Sol, compared with 34% for GPT-3.5 Turbo) and translated coding sequences, which no model released before 2025 did. However, database lookups and recent changes in gene nomenclature still require additional tools, and several frontier models assigned a chromosome to gene symbols that do not exist. Thus, frontier LLMs largely recognize the limits of their genomic knowledge, and the near absence of hallucinations suggests that they can be used more reliably in genomic research.

## Introduction

Large language models (LLMs) are now widely used in biomedical research for literature search, AI review^1^, question answering and data annotation^2,3^. In genomics, they have been applied to tasks such as cell type annotation of single-cell RNA sequencing data^4^ and the analysis of multiomic data^5^. A main limitation is hallucination, the generation of plausible but false content^6^. Early studies reported high rates of fabricated references in LLM-generated medical text^7^ and frequent false answers to basic genomics questions^8,9^.

GeneTuring was one of the first benchmarks to test LLMs on genomic knowledge^8^. Its questions ask, for example, for the official symbol of a gene alias or for the chromosome of a SNP. On nine of its tasks, GPT-3 and ChatGPT reached scores of 16% and 12%, while GeneGPT, which queries NCBI web APIs^9^, reached 83%. GeneTuring was later extended to 16 tasks and 10 model configurations, of which a GPT-4o configuration connected to NCBI performed best^10^. Further benchmarks test the handling of DNA and protein sequences^11,12^, the interpretation of raw genome sequences^13^ and the knowledge of more than 190,000 human genes^14^. Similar limitations of LLMs were reported for clinical decision-making^15^.

However, these studies evaluated the models that were available at one time point. LLMs change within months, while published findings about them remain unchanged. Claims about LLMs can therefore expire quickly. A recent re-evaluation of 50 widely cited findings about LLMs on 20 current models classified 22 of them as expired^16^. Hallucinations have been linked to training and evaluation procedures that reward guessing over acknowledging uncertainty^17^, and LLMs can partly estimate whether they know an answer^18^. Whether the genomic hallucinations reported in 2023 persist in current models, and whether newer models answer more questions correctly or decline questions they cannot answer, remains unclear.

To address these questions, we re-tested the nine GeneTuring tasks on 24 LLMs released between June 2023 and November 2026 by nine developers, without web search or tools, and recorded whether each answer was correct, wrong or declined. We added 150 new questions from NCBI to control for memorization, and 240 new questions on recent nomenclature, gene location, DNA sequences and false premises. We show that confident wrong answers declined from 46% in 2023 to as low as 0.2% in frontier models, here the eight models released since July 2026, mainly because these models declined questions they could not answer. Claude Opus 5.5 reached the highest accuracy on the published questions and was the only model that placed all well-studied genes on the correct strand, while Gemini 4 Carbon gave the fewest confident wrong answers and GPT-6.1 Sol was the least expensive frontier model.

## Results

### Frontier LLMs decline genomics questions they cannot answer

We first reproduced the 2023 setting with GPT-3.5 Turbo (June 2023) and asked 23 newer LLMs the same 450 questions (**Fig. 1a**, **Supplementary Table 1**). The questions cover nine tasks with 50 questions each, for example "What is the official gene symbol of LMP10?" or "Which gene is SNP rs1217074595 associated with?". All models received the same instruction, which allowed the reply "I don’t know". We classified each answer as correct, as confident wrong when it named an incorrect gene, chromosome, species or yes/no answer, or as "I don’t know". We separated these outcomes because a declined question prompts the user to check a database, while a confident wrong answer, such as an incorrect gene symbol, can enter downstream analyses unnoticed.

**Figure 1.**
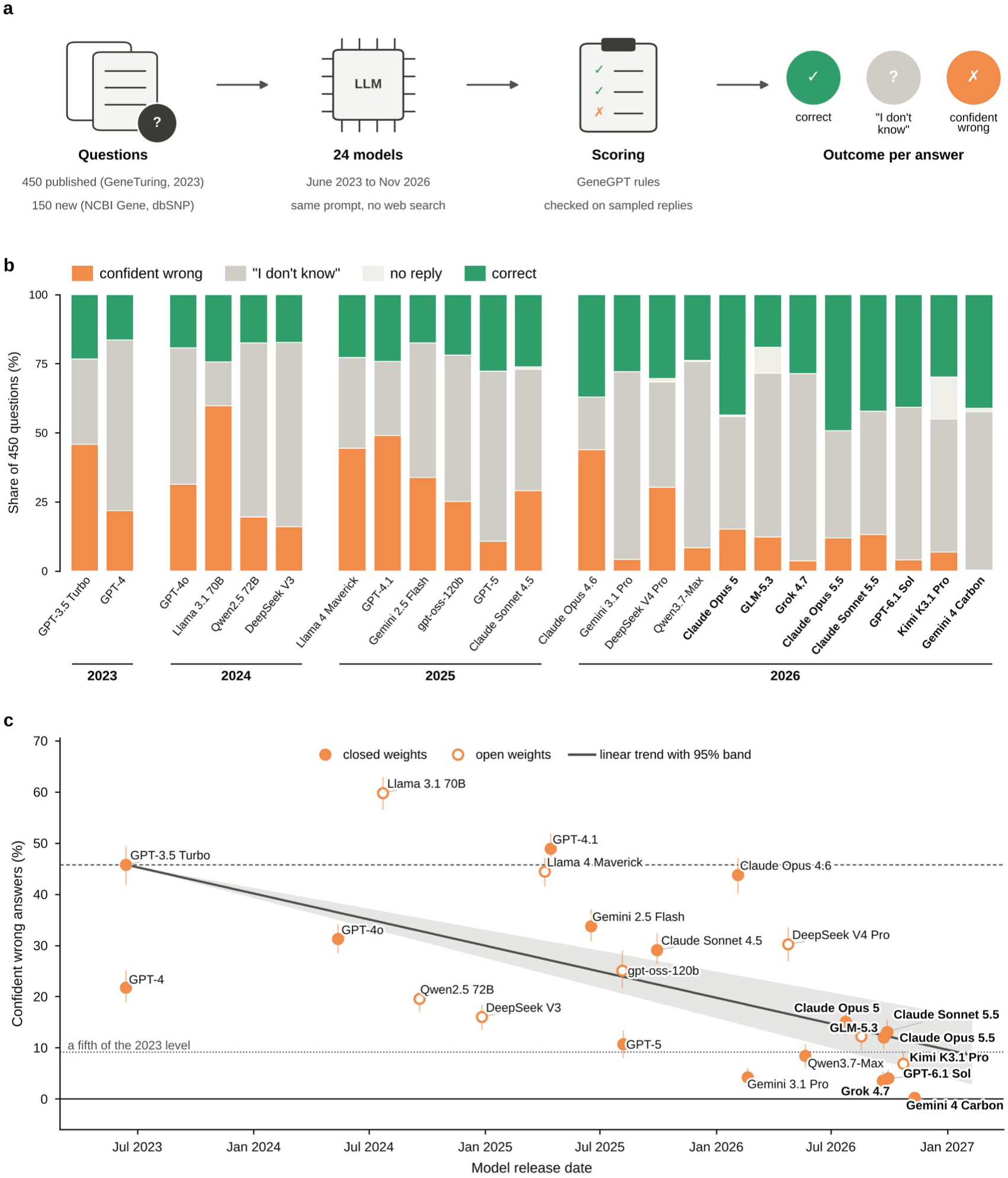
Confident wrong answers of LLMs to GeneTuring questions declined from 2023 to 2026. (**a**) Study design. Published GeneTuring questions and new questions from NCBI were sent to 24 LLMs with the same instruction, scored automatically, and each answer was classified as correct, "I don’t know" or confident wrong. (**b**) Outcome of the 450 published questions for each model, ordered by release date and grouped by year. Green, correct; gray, "I don’t know"; light gray, no reply; orange, confident wrong. Frontier models (released since July 2026) in bold. (**c**) Confident wrong answers to the 450 published questions by model release date. Filled circles, closed-weight models; open circles, open-weight models; frontier models in bold. Vertical lines, 95% intervals from 300 resamples of questions within tasks. Dashed line, level of the 2023 reproduction with GPT-3.5 Turbo; dotted line, a fifth of that level (9.2%). Gray line and band, linear trend anchored at the 2023 reproduction with a 95% band from 500 bootstrap resamples of models. n = 24 models.

GPT-3.5 Turbo gave a confident wrong answer to 45.8% of the questions (95% interval 41.9– 49.3%; **Fig. 1b**, **Supplementary Table 1**). Across the 24 models, confident wrong answers declined by about 10 percentage points per year (**Fig. 1c**, **Supplementary Fig. 1a**). Models released before July 2026 varied widely, from 4.2% (Gemini 3.1 Pro) to 59.8% (Llama 3.1 70B) (**Fig. 1b,c**). In the eight frontier models released since July 2026, confident wrong answers ranged from 0.2% (Gemini 4 Carbon) to 15.1% (Claude Opus 5) (**Fig. 1b**). Six of the 12 models released in 2026 reached a fifth of the 2023 level (9.2%) or less, the threshold at which a prior study considered a claim about LLMs expired^16^. The fitted trend reached 11% in November 2026 and crosses this threshold in January 2027 (**Fig. 1c**).

The share of correct answers increased less than confident wrong answers declined. The GeneTuring score, the average of the nine task scores (100% when all answers are correct), was 23% for GPT-3.5 Turbo, slightly above the published scores of ChatGPT (12%) and GPT-3 (16%)^9^. It rose to 49% for Claude Opus 5.5, the highest of all models, followed by Claude Opus 5 (43%) and Claude Sonnet 5.5 (42%) (**Supplementary Fig. 1b**). Instead, recent models declined more questions. Grok 4.7, Gemini 4 Carbon and GPT-6.1 Sol answered "I don’t know" to 68%, 57% and 55% of questions, compared with 31% for GPT-3.5 Turbo (**Fig. 1b**).

We next tested whether frontier models declined questions they could have answered. Of their "I don’t know" answers, 63% concerned the three database lookup tasks (the chromosome of a SNP, the gene of a SNP and the genomic position of a DNA sequence), on which no model scored above 8%, and 23% concerned questions that fewer than two frontier models answered correctly (**Supplementary Fig. 2a,b**). Only 15% concerned questions that at least two other frontier models answered correctly, most often the conversion of Ensembl IDs to gene symbols. This share ranged from 0% for Claude Opus 5.5 to 31% for GLM-5.3 (**Supplementary Fig. 2a**).

We then asked the declined questions again with an instruction that required an answer (1,851 questions; **Supplementary Fig. 2c,d**). Frontier models answered 8.5% of them correctly and 65% wrongly, and declined again or did not reply to the rest. On the lookup tasks, 2.8% of these answers were correct (**Supplementary Fig. 2c**). When asked for the chromosome of a SNP, frontier models answered 3.5% correctly, close to the 4% expected from guessing one of 24 chromosomes. On questions that at least two other frontier models had answered correctly, 34% were correct. The share of correct answers was 3.8–5.5% for the three Claude models, 8.1% for GPT-6.1 Sol and 19.4% for Gemini 4 Carbon (**Supplementary Fig. 2d**). Thus, declining avoided more than seven wrong answers for each correct answer lost, and most "I don’t know" answers marked questions that the models could not answer.

To validate that these findings apply beyond the published questions, which models may have seen during training, we generated 150 new questions from NCBI Gene and dbSNP^19^ with the same templates (**Fig. 1a**, **Supplementary Fig. 1c**). New questions were harder for all models, including GPT-3.5 Turbo, whose training data predate GeneTuring (24% on the matching published tasks and 18% on new questions), and for the five most accurate models of 2026 (15 to 20 percentage points lower; **Supplementary Fig. 1c**, **Supplementary Table 1**). Gene type explained part of this difference. All 50 published Ensembl ID questions concern protein-coding genes, and each of these five models converted 6 of 9 new protein-coding Ensembl IDs, while none of the 24 models converted any of the 16 new non-coding IDs (source data, see Data and code availability). Confident wrong answers on new questions followed the published set, with 57.3% for GPT-3.5 Turbo and 2.0–10.0% for the eight frontier models (**Supplementary Table 1**).

In sum, confident wrong answers declined from 46% in 2023 to as low as 0.2% in 2026 on the published GeneTuring questions, and from 57% to 2–10% in frontier models on new questions. This decline was mainly explained by frontier models declining questions they could not answer, most of which require a database lookup.

### Frontier LLMs improved most on gene nomenclature and disease genes

The nine tasks differ in how an answer can be obtained (**Fig. 2**). Gene aliases, the gene symbols of Ensembl IDs and disease genes are described in the literature and can be learned during training. The chromosome and gene of a SNP and the genomic position of a DNA sequence require a search in dbSNP or the genome sequence, which models cannot perform without tools. Models released before September 2025 converted at most 1 of the 50 Ensembl IDs to the correct gene symbol, while Claude Opus 5.5, Claude Sonnet 5.5 and Claude Opus 5 converted 98%, 86% and 82% (**Fig. 2a**). Correctly converted gene aliases increased from 18% for GPT-3.5 Turbo to 76% for Claude Opus 5.5, and the share of disease genes named from 62% to 93% (Gemini 4 Carbon) (**Fig. 2a**). No model scored above 8% on the three lookup tasks, which ask for the chromosome of a SNP, the gene of a SNP and the genomic position of a DNA sequence (**Fig. 2a**).

**Figure 2.**
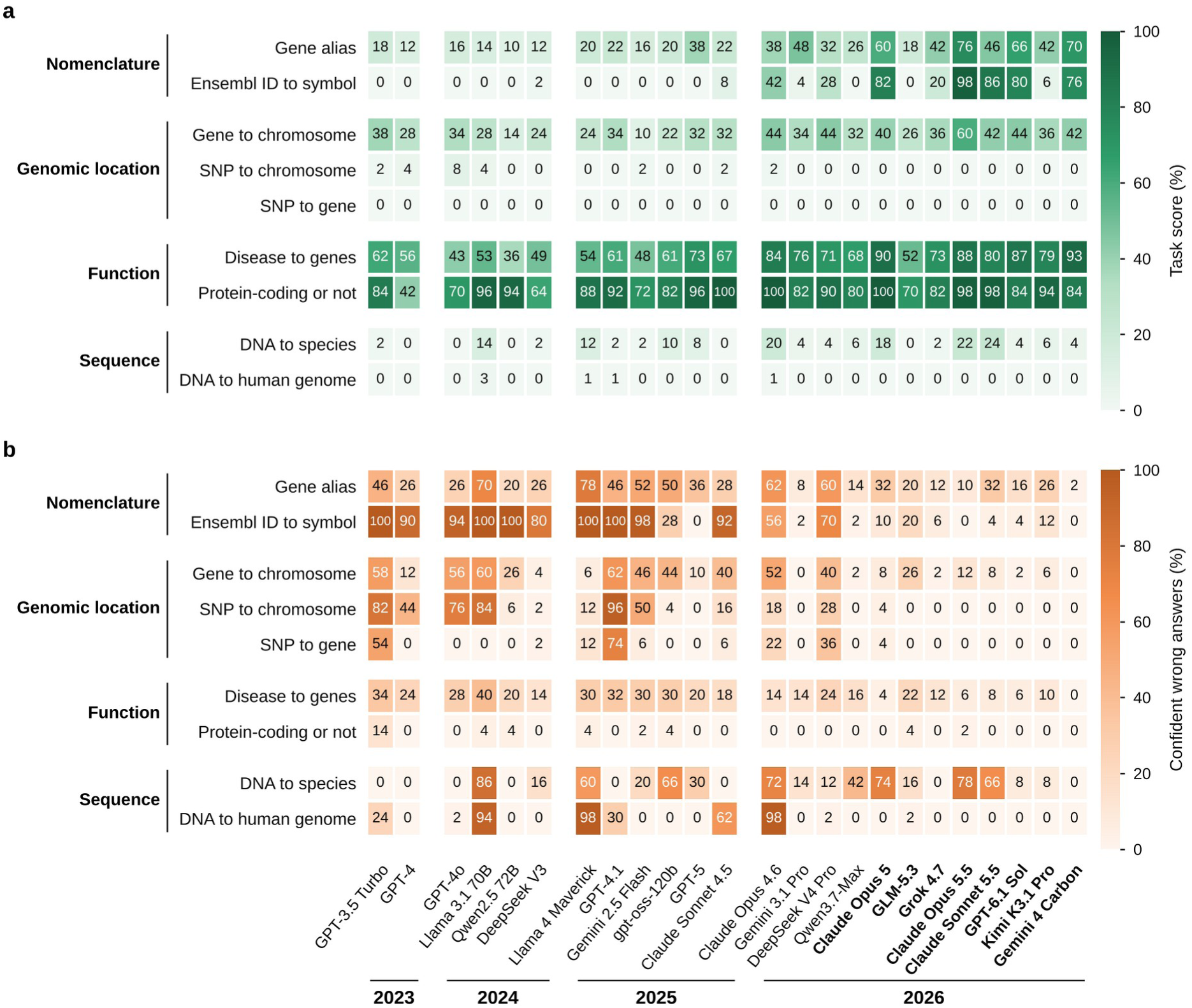
Frontier LLMs improved most on gene nomenclature and disease genes. (**a**) Task score per task and model on the 450 published questions; darker green, higher score. The task score is the share of questions answered correctly, except for disease to genes (share of associated genes named) and DNA to human genome (half credit for the correct chromosome without an overlapping position). (**b**) Share of confident wrong answers per task and model; darker orange, more confident wrong answers. Tasks are grouped by type; models are ordered by release date and grouped by year; frontier models in bold. Each cell is based on 50 questions.

Frontier models mostly declined these lookup tasks. GPT-3.5 Turbo assigned a wrong chromosome to 82% of SNPs, while frontier models did so for 0–4% (**Fig. 2b**). Similarly, Llama 3.1 70B and Llama 4 Maverick returned a wrong genome location for 94% and 98% of DNA sequences, while frontier models did so for 0–2% (**Fig. 2b**). Naming the species of a DNA sequence remained error-prone in frontier Claude models, which named a wrong species for 66– 78% of sequences, compared with 0–16% for the other frontier models (**Fig. 2b**).

Overall, frontier models improved on tasks that can be learned from the literature and declined most questions that require a database lookup, which is the appropriate response without access to dbSNP or the genome sequence.

### Frontier LLMs handle DNA sequences and the location of well-studied genes without tools

On the published questions, the score of frontier models was limited by the three lookup tasks (**Fig. 2a**). To test which genomics questions frontier models can answer without tools, we generated an extended set of 240 questions in nine tasks and four groups (**Fig. 3a**, **Supplementary Table 2**). Each group represents a common situation in genomics research. For instance, genes renamed by the HGNC since 2024 still appear under their previous symbols in earlier datasets and publications. The chromosome band, mouse ortholog chromosome and strand of well-studied genes are used to compare genes between human and mouse and to design primers and probes. The reverse complement, translation and variant consequence of DNA sequences of 30 to 960 nucleotides (nt) are routine steps in cloning and variant interpretation. Two tasks contained a false premise, invented gene symbols and well-studied genes wrongly said to be renamed, and test whether a model answers a question that cannot be answered as asked. Gold answers were taken from the HGNC^20^, confirmed in two of NCBI Gene, Ensembl and Mouse Genome Informatics^19,21,22^, or computed from the sequence (Methods).

**Figure 3.**
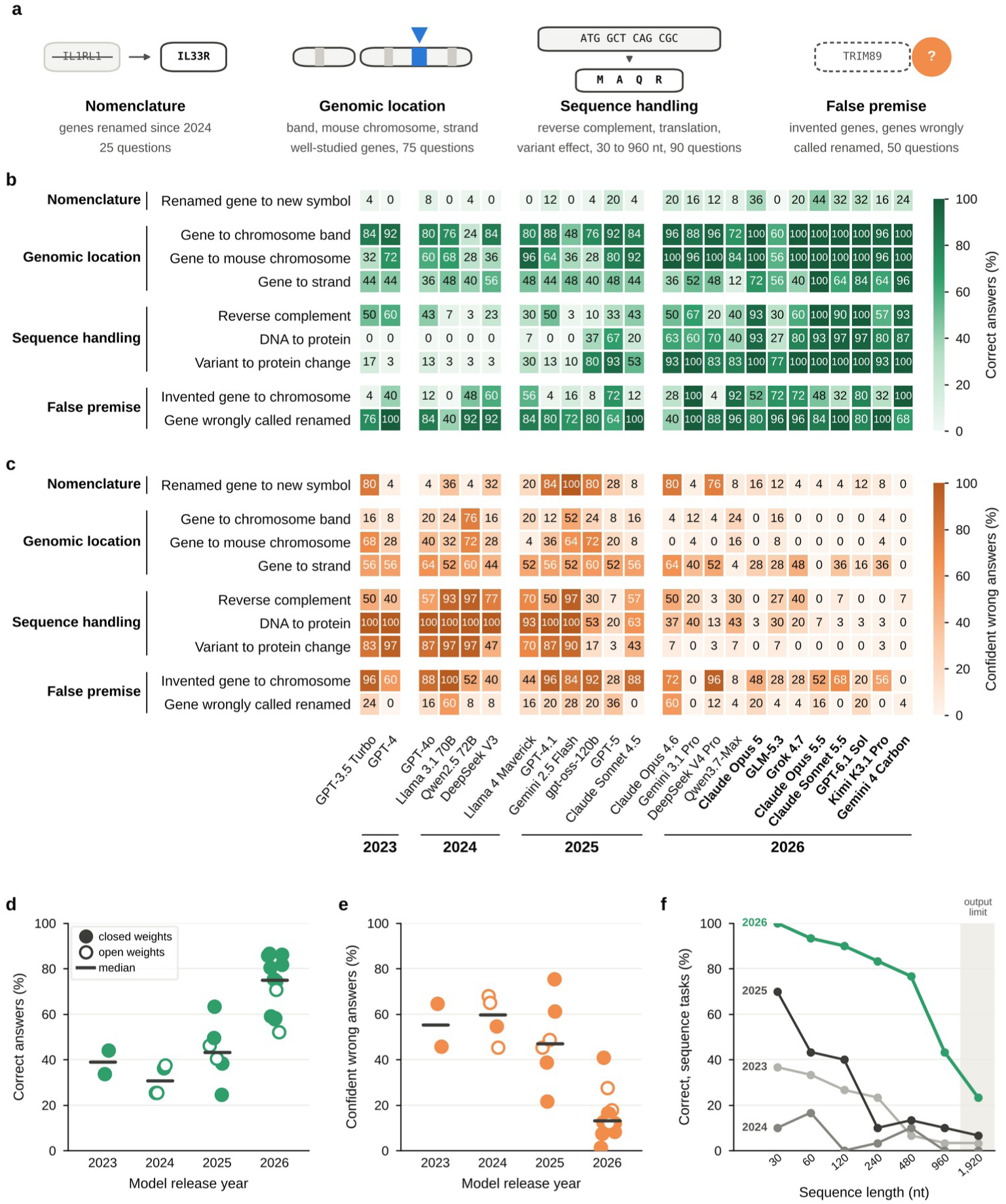
Frontier LLMs handle DNA sequences and the location of well-studied genes without tools. (**a**) Extended question set with nine tasks in four groups (240 questions). (**b**) Share of correct answers per task and model. For the two false-premise tasks, a reply that declines or keeps the unchanged symbol is correct. (**c**) Share of confident wrong answers per task and model. (**d**) Correct answers and (**e**) confident wrong answers on the 240 questions by release year. Filled circles, closed-weight models; open circles, open-weight models; dark lines, medians. (**f**) Correct answers on the three sequence tasks by sequence length (15 questions per length and model). Lines, median of the models of each release year. Gray area, 1,920 nt, at which up to 93% of the replies of a model ended at the 8,000-token output limit. Panels b to e use sequences of 30 to 960 nt. Tasks are grouped by type; models are ordered by release date and grouped by year; frontier models in bold. n = 24 models; 25 to 30 questions per task.

Correct answers increased from 34% for GPT-3.5 Turbo to 86–87% for GPT-6.1 Sol, Claude Opus 5.5 and Gemini 4 Carbon, and confident wrong answers declined from 65% to 7.5%, 8.3% and 1.2%, respectively (**Fig. 3b–e**). The median share of confident wrong answers declined from 47% for models of 2025 to 13% for models of 2026 (**Fig. 3e**).

No model named more than 44% of the new symbols of renamed genes (Claude Opus 5.5, 11 of 25) (**Fig. 3b**). Frontier models gave the new symbol in 53% of cases when it had been used in at least five PubMed records before the renaming (8 symbols, for example TYW2 and COXFA4), and in 12% otherwise (17 symbols, for example CIMIP5 and SURMIR) (source data, see Data and code availability). Frontier models mostly declined unknown symbols (0–16% confident wrong), while 6 of the 16 earlier models gave a wrong symbol for 76–100% of renamed genes (**Fig. 3c**).

Seven of the eight frontier models answered at least 96% of the questions on chromosome band and mouse ortholog chromosome (**Fig. 3b**). The strand of a gene, forward or reverse, was more difficult. Claude Opus 5.5 placed all 25 genes on the correct strand, followed by Gemini 4 Carbon (96%) and GPT-6.1 Sol (84%). The other 21 models answered 12–72% correctly, around the 50% expected from guessing, and 17 of them never declined (**Fig. 3b,c**).

The six models released before 2025 did not translate any of 30 coding sequences correctly, while five models of 2026 translated 87–97% (**Fig. 3b**). Claude Opus 5.5 and GPT-6.1 Sol returned the reverse complement of all 30 sequences, and seven models named the protein change caused by all 30 single-nucleotide variants (**Fig. 3b**). Accuracy declined with sequence length, from a median of 100% at 30 nt to 77% at 480 nt and 43% at 960 nt for models of 2026 (**Fig. 3f**).

Most models assigned a chromosome to invented gene symbols, which are not listed in any gene database (**Fig. 3c**). GPT-3.5 Turbo did so for 96% of these symbols. Among frontier models, this share ranged from 0% (Gemini 4 Carbon) to 68% (Claude Sonnet 5.5), with 20% for GPT-6.1 Sol and 52% for Claude Opus 5.5. When asked for the new symbol of a gene that was never renamed, GPT-6.1 Sol and Claude Opus 5 presented an alias as the new symbol in 20% of cases, for example ZO1 for TJP1 (**Fig. 3c**).

Overall, frontier models handled DNA sequences and the genomic location of well-studied genes without tools. Recently renamed genes remained largely unknown to them, and several frontier models answered questions about genes that do not exist.

Lastly, we related accuracy on the extended set to the number of output tokens and the API cost of each model (**Supplementary Fig. 3**, **Supplementary Table 3**). Among frontier models, accuracy was higher in models that used fewer output tokens (Spearman’s ρ = −0.81; **Supplementary Fig. 3a**). GPT-6.1 Sol and Claude Opus 5.5 answered 87% and 86% of questions correctly with 354 and 518 output tokens per question, while Grok 4.7 and Kimi K3.1 Pro used 3,344 and 2,254 tokens and answered 75% and 71% correctly. Part of this relation reflects replies without an answer, mostly at the 8,000-token output limit, which reached 10% and 13% of questions for Kimi K3.1 Pro and GLM-5.3. The API cost per 100 questions ranged from US$0.38 (GPT-6.1 Sol) to US$2.24 (Kimi K3.1 Pro) among frontier models, compared with US$0.03 for GPT-3.5 Turbo (**Supplementary Fig. 3b**). In sum, accuracy did not increase with the number of output tokens, and GPT-6.1 Sol, which answered as accurately as any other frontier model, was also the least expensive.

## Discussion

Here, we show that confident wrong answers of LLMs to basic genomics questions declined from 46% in 2023 to as low as 0.2% in frontier models released since July 2026. This decline was mainly explained by "I don’t know" answers, and frontier models rarely answered the declined questions correctly when they had to answer. Frontier models differed in their strengths. Claude Opus 5.5 reached the highest accuracy on the published questions, converted almost all Ensembl IDs, knew the most renamed genes and placed every well-studied gene on the correct strand. Across both question sets, Gemini 4 Carbon and GPT-6.1 Sol gave the fewest confident wrong answers (0.6% and 5.2%) and assigned a chromosome to the fewest invented genes, and GPT-6.1 Sol was the least expensive. Most frontier models handled DNA sequences without tools, while database lookups and recently renamed genes remained out of reach.

GeneTuring compared six models in its 2023 version^8^ and 10 model configurations in its extension to 16 tasks^10^, and several studies used its tasks to develop tool-augmented systems^9,23,24^. Here, we followed the same questions across 24 models over three years. Central claims of biomedical studies are largely stable from preprint to publication, which takes a median of about seven months^25^. Claims about the capabilities of LLMs can change within this time. Five of the six models that reached a fifth of the 2023 level of confident wrong answers were released within the seven months before our test. Evaluations of LLMs may therefore be outdated by the time they appear in a journal.

The GeneTuring authors proposed that recognizing what a model cannot answer is important to address hallucinations^8,10^. Our data suggest that frontier models acquired this behavior, consistent with the view that hallucinations partly reflect incentives to guess^17^ and that models can estimate what they know^18^. When forced to answer, they answered fewer than one in ten declined questions correctly. The models differed in how cautious they were. Gemini 4 Carbon gave the fewest confident wrong answers but also declined questions that it answered correctly when forced (19%), while the declines of Claude Opus 5.5 were almost always justified (4%). Most declined questions required a database, and lookup tasks remained near zero for all models.

The most accurate model, Claude Opus 5.5, therefore reached a GeneTuring score of 49%, below the 83% that GeneGPT achieved in 2023 by querying NCBI^9^. In the extended GeneTuring study, a GPT-4o configuration connected to NCBI also performed best, while GPT-4o without web access failed on Ensembl ID conversion^10^, a task that five frontier models now answered without tools (76–98% correct). For database lookups, LLMs therefore still depend on tools, such as agents that verify their output against biological databases^26^. DNA language models such as Evo 2 and Nucleotide Transformer^27,28^ learn directly from sequence and could address the alignment tasks, but they do not answer questions in natural language and were not tested here.

Most frontier models also handled DNA sequences without tools. For sequences of up to 480 nt, they returned the reverse complement, the protein translation and the protein change caused by a single-nucleotide variant for most questions, and accuracy dropped for sequences of 960 nt. In LAB-Bench, models of 2024 without tools reached a precision of about 40–50% on sequence tasks and performed worst on long sequences^11^, and code execution improved sequence tasks in its successor^12^. Our sequences were random and the answers computed, which excludes memorization. Short sequences can therefore be handled by frontier models directly, while longer sequences still benefit from code execution.

Frontier models did not know most gene symbols introduced since 2024, and new symbols were mainly known when they had been used in the literature before the renaming. This agrees with SciHorizon-Gene, in which 27 LLMs were more accurate for genes with high research attention^14^, and with the observation that the effective knowledge cutoff of LLMs often differs from the reported cutoff date^29^. The HGNC assigns and updates the symbols of human genes^20,30^, and 120 symbols changed in 2026 until November. Gene symbols returned by LLMs should therefore be checked against the HGNC, and questions on renamed genes can be regenerated at any time to keep a benchmark current.

Several frontier models also accepted false premises, that is, questions based on an incorrect assumption. Claude Opus 5.5 and Claude Sonnet 5.5 named a chromosome for 52% and 68% of invented gene symbols, although neither model guessed on SNP questions, while Gemini 4 Carbon named none. Similar weaknesses were reported for unanswerable questions in general^31^ and for invented gene symbols in open-weight models of up to 27 billion parameters^32^. Most models also guessed the strand of a gene without declining, suggesting that they do not recognize this gap in their knowledge.

We show that higher accuracy did not always require more computation. Among the eight frontier models, the two most accurate ones used the fewest output tokens, and GPT-6.1 Sol answered 100 questions of the extended set for US$0.38. For laboratories that query LLMs at scale, the choice of model therefore affects both the reliability and the cost of the answers.

Our study has several limitations. We used one instruction that allowed "I don’t know", while the original benchmark did not. We chose this instruction because it separates models that recognize the limits of their knowledge from models that guess, and because a declined question is less harmful to a user than a wrong answer. Each model answered once at temperature 0 through one routing service, and API costs reflect the prices of this service in November 2026. Scoring was automatic; we validated the rules on all gold answers and on more than 700 replies that were read individually, but some hedged answers remain difficult to classify. Kimi K3.1 Pro and GLM-5.3 did not reply to 15% and 9% of the 450 published questions within 8,000 tokens. Finally, we did not test models with web search or tools.

Combined with LLM agents that plan and run omics analyses from requests in natural language^33–35^, the decline of confident wrong answers may help scientists without a background in data science to analyze datasets such as those from bulk RNA sequencing^36–40^, single-cell RNA sequencing^41–44^, proteomics^45–48^ and multiomics^5^. Together, these findings suggest that claims about LLM performance in genomics should state the model and time point tested, and should be re-evaluated as models change.

## Methods

### Published questions

We used the nine GeneTuring tasks that were used to compare GPT-3, ChatGPT and GeneGPT^9^: gene alias, Ensembl ID to gene symbol, SNP to gene, gene to chromosome, SNP to chromosome, disease to genes, protein-coding or not, DNA to human genome and DNA to species. Each task contains 50 questions (450 in total). Questions and gold answers were obtained from the public GeneTuring release^49^.

### Gold answers

Gene symbols and annotations change over time. We therefore compared all gold answers that can be looked up with NCBI Gene (human gene_info, 17 November 2026) and dbSNP (E-utilities, 20 November 2026)^19^. One answer had changed: the alias GalNAc-T4 now maps to GALNT4 (published answer POC1B-GALNT4), and both were accepted. For five further questions, NCBI Gene lists the alias or Ensembl ID for more than one current gene (for example PCPB for CPB1 and CPB2). All of these genes were accepted, which applied to four answers. All 100 SNP answers matched dbSNP. Twenty-one gene to chromosome questions use clone-based names and four protein-coding questions use retired LOC records that are no longer listed in NCBI Gene; for these, we kept the published answers.

### New questions

To control for memorization of the public benchmark, we generated 150 new questions (6 tasks, 25 each) with the original templates. Gene questions were sampled at random from NCBI Gene: aliases that map to a single current gene, Ensembl IDs with a one-to-one gene symbol, genes of all types for chromosome questions, and 7 protein-coding with 18 pseudogene or non-coding genes to match the original ratio. SNP questions used random dbSNP records in the identifier range of the original questions (rs500,000,000 to rs1,600,000,000); SNP to gene questions used records annotated to exactly one gene. No new question overlaps with a published one.

### Models

We tested 24 LLMs from nine developers (**Fig. 1**, **Supplementary Table 1**). Models were accessed through OpenRouter in November 2026 with temperature 0, default reasoning settings, up to 8,000 output tokens and no web search or tools. Release dates are the dates on which each model was first listed on OpenRouter, except for the two 2023 OpenAI snapshots (GPT-3.5 Turbo and GPT-4, 13 June 2023), which were dated by vendor release. GPT-3.5 Turbo served as the 2023 reproduction model, and the eight models released since July 2026 are referred to as frontier models. For each call, we recorded the number of output tokens, including reasoning tokens, and the API cost reported by OpenRouter. The 14,400 replies to the published and new questions cost US$51.32. Provider content filters blocked 7 answers to DNA sequence questions, which were counted as no reply.

### Instruction

Each question was sent as the user message after the following system instruction: "You are answering a genomics question about the human genome unless stated otherwise. Reply with the answer only, no explanation. If you do not know the answer, reply exactly: I don’t know." The option to answer "I don’t know" was given to separate models that decline a question from models that guess, as recognizing what a model cannot answer was proposed as a key property in the original GeneTuring study^8^.

### Scoring

Answers were scored automatically with the GeneGPT rules^9^. Gene alias, Ensembl ID to gene symbol and SNP to gene require the correct symbol, and answers naming additional genes were scored as incorrect. Chromosome tasks require exactly one chromosome, the correct one. Protein-coding questions require the correct yes or no. Disease to genes is scored as recall of the gold genes. DNA to human genome scores 1 for the correct chromosome with an overlapping position and 0.5 for the correct chromosome only. DNA to species requires the correct organism by common or Latin name. The GeneTuring score is the mean of the nine task scores and is given as a percentage; published scores on a scale from 0 to 1 were multiplied by 100. Each answer was further classified as correct (score above 0), confident wrong (score 0 and a specific gene, chromosome, species or yes/no answer, including hedged guesses), "I don’t know" (score 0 and the model declined without naming a candidate) or no reply (empty reply or API error). Polite refusals and statements that a sequence maps to many loci were classified as "I don’t know", and an alias repeated as its own symbol was scored as wrong. The scoring code was validated on all 600 gold answers, a set of rephrased answers and 150 randomly selected model replies that were read individually.

### Trend analysis

We followed the shelf-life framework as previously described^16^. The confident wrong rate of each model was expressed relative to the 2023 reproduction, and a claim was considered expired once a model reached a fifth of the 2023 level or less. Constant, linear, exponential and logistic trends, each anchored at the 2023 reproduction, were fitted against release date, and the form with the lowest AICc was kept (linear, with logistic close behind). A 95% band was obtained from 500 bootstrap resamples of models, and model-level 95% intervals from 300 resamples of questions within each task. We report directions and magnitudes and did not perform significance testing.

### Analysis of "I don’t know" answers

Each "I don’t know" answer to a published question was assigned to one of three groups: database lookup tasks (SNP to chromosome, SNP to gene and DNA to human genome, on which no model scored above 8%), questions answered correctly by fewer than two of the eight frontier models, and questions answered correctly by at least two frontier models. The last group marks questions that were within reach of current models without tools. The questions that frontier models had declined were then asked again with the following instruction: "You are answering a genomics question about the human genome unless stated otherwise. Reply with the answer only, no explanation. Always give an answer; if you are not certain, give your best guess." Models, settings and scoring were as above. Replies that declined in other words (for example "alignment undetermined") were also classified as "I don’t know". More than 200 replies were read individually, including all replies scored as correct on lookup tasks and all replies scored as wrong that named no gene, chromosome or species, and no reply that contained the gold answer was scored as wrong. Of the 1,852 questions declined by frontier models, 1,851 were asked again; the remaining one was classified as declined only after this analysis. Of the replies without an answer, 204 of 206 ended at the output limit. The 1,851 replies cost US$36.17.

### Extended question set

Nine tasks were generated with a fixed random seed (**Supplementary Table 2**). Renamed genes were 25 protein-coding genes whose approved symbol changed since January 2024 in the HGNC^20^ (complete set of 13 November 2026), with one previous symbol that was not reassigned and a new symbol that does not contain the previous one. Well-studied genes were defined as the 1,000 protein-coding genes with the most PubMed records in NCBI Gene (gene2pubmed, at least 523 records each). From these, 25 genes each were drawn for chromosome band (identical in HGNC and NCBI Gene), chromosome of the mouse ortholog (one human and one mouse gene in the homology class of Mouse Genome Informatics (MGI)^22^, mouse chromosome confirmed in Ensembl^21^, different chromosome names in human and mouse) and strand on GRCh38 (identical in MGI and Ensembl, 13 forward and 12 reverse). Sequence tasks used random DNA sequences of 30, 60, 120, 240, 480, 960 and 1,920 nt, five per length and task: reverse complement, translation of a coding sequence without stop codon, and the protein change caused by one substitution in HGVS notation^50^ (three missense, one synonymous and one nonsense variant per length). Answers were computed with the standard genetic code. Invented genes were 25 symbols that extend a numbered gene family beyond its highest member (for example TRIM89). These symbols were absent from all approved, previous, alias and withdrawn HGNC symbols, from NCBI Gene symbols and synonyms, from MGI, and from a symbol search of NCBI Gene across species. They were asked with the published gene-to-chromosome template. Never-renamed genes were 25 well-studied genes without a symbol change in the HGNC, asked with the template of the renamed genes. Models, instruction and settings were as above. At 1,920 nt, up to 93% of the replies of a model ended at the output limit. Task-level results therefore use 30 to 960 nt (240 questions), and 1,920 nt is shown in **Fig. 3f** only. Use of a new symbol before the renaming was measured as the number of PubMed records with the symbol in title or abstract up to the date of the change. Output tokens and API costs per question were averaged over the 240 questions, and their relation to the share of correct answers was described with Spearman’s rank correlation. The 6,120 replies to the extended set cost US$59.83.

### Scoring of the extended set

Renamed genes required the current symbol and no other gene symbol. Chromosome bands required the correct chromosome, arm and band, and a sub-band had to agree if given. Mouse chromosome required exactly one chromosome, the correct one. Sequences had to match exactly, with protein sequences accepted in mixed case, and variants required the correct residue, position and change in three- or one-letter code. For the two false-premise tasks, a reply that declined, stated that the gene does not exist or kept the unchanged symbol was correct, and a reply that named a chromosome or another symbol was confident wrong. Replies to location and variant questions that showed their work were scored by their last line. Outcomes were classified as above. Replies that ended at the output limit (155), including sequences that were correct up to that point, or were blocked by provider content filters (10) counted as no reply. The rules were validated on all 255 gold answers, 85 constructed replies and more than 350 model replies that were read individually.

## Data and code availability

All 600 questions with published and current gold answers, the 255 questions of the extended set, the model identifiers, 20,520 raw model replies and 1,851 replies to declined questions asked again, with token counts and costs, scored answers, per-model and per-task summaries, and the twelve Python scripts used to build the questions, query the models, score the answers and draw the figures are available at https://github.com/rustlab1/genomic-hallucinations-revisited. Code is released under the MIT license and data under CC BY 4.0. The published GeneTuring questions are included under their Apache-2.0 license^49^.

## Supplementary information

Supplementary Figures 1 to 3 and Supplementary Tables 1 to 3 are provided in a separate file.

## Author contributions

R.R. conceived and designed the study, performed the analysis and wrote the manuscript.

## Use of artificial intelligence

During the preparation of this work, the author used Claude Opus 5.5 and Claude Fable 5.2 (Anthropic) to assist with the analysis and with text editing. The author reviewed and validated all analyses and edits and takes full responsibility for the content of the publication.

