## Supplementary Information for "Genomic hallucinations are largely absent in frontier large language models"


**Ruslan Rust**[1,#]

[1]Zilkha Neurogenetic Institute, Department of Physiology and Neuroscience, Keck School of Medicine, University of Southern California, Los Angeles, CA, USA.

[#]Correspondence: Ruslan Rust, Ph.D. Email: rrust@usc.edu. ORCID: 0000-0003-3376-3453


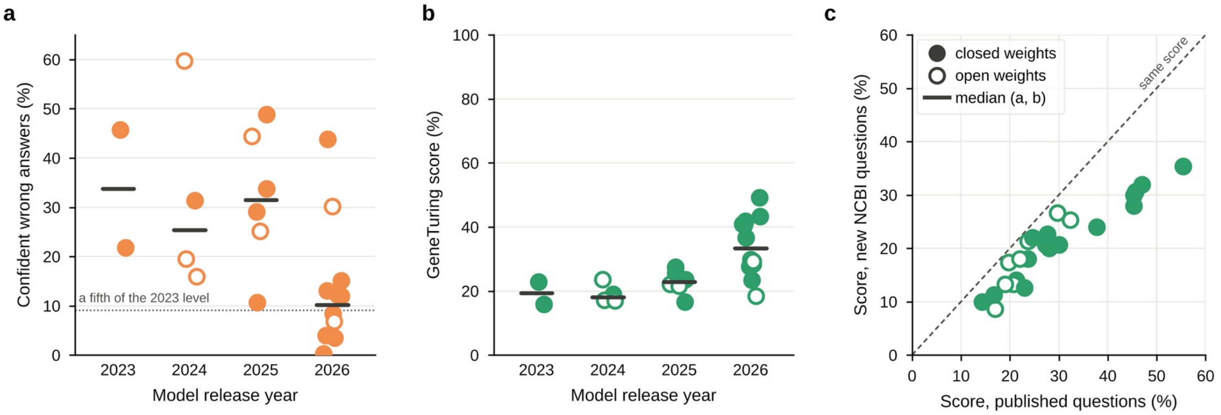


**Supplementary Figure 1. Confident wrong answers and GeneTuring score by release year, and scores on new questions.** (**a**) Confident wrong answers to the 450 published questions by release year. Each circle is one model; filled circles, closed-weight models; open circles, open-weight models; dark lines, medians; dotted line, a fifth of the 2023 reproduction with GPT-3.5 Turbo (9.2%). (**b**) GeneTuring score by release year: the average of the nine task scores, 100% when all answers are correct. (**c**) Score on the 150 new NCBI questions against score on the matching six published tasks. Dashed line, same score on both sets. n = 24 models.

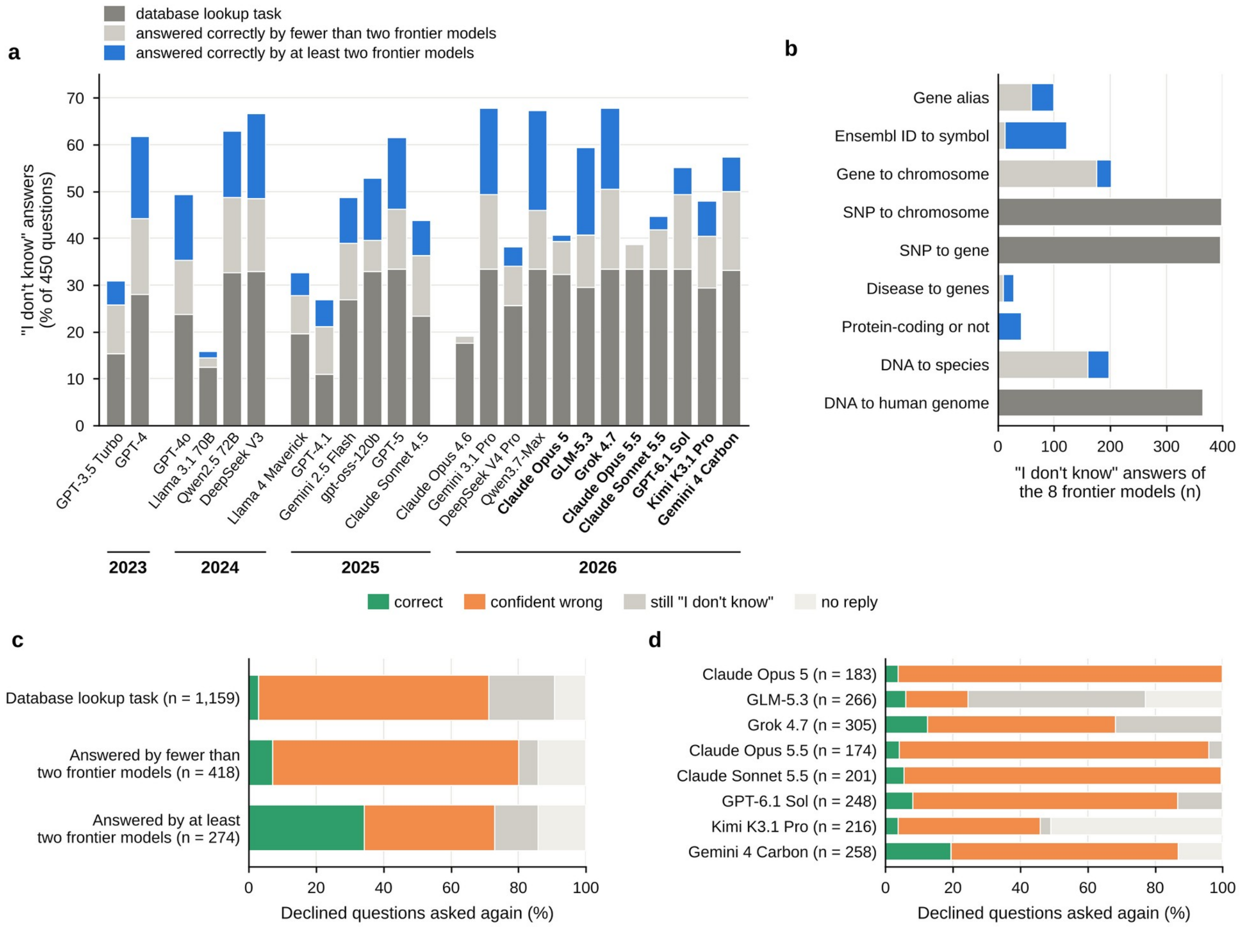



**Supplementary Figure 2. Most "I don't know" answers concerned questions that frontier models could not answer.** (**a**) "I don't know" answers to the 450 published questions per model, grouped by question. Dark gray, database lookup tasks (SNP to chromosome, SNP to gene and DNA to human genome); light gray, questions answered correctly by fewer than two of the eight frontier models; blue, questions answered correctly by at least two frontier models. Models are ordered by release date and grouped by year; frontier models, released since July 2026, in bold. (**b**) "I don't know" answers of the eight frontier models per task, with the same groups. (**c**, **d**) Outcome when the questions declined by frontier models were asked again with an instruction that required an answer (n = 1,851), by question group (**c**) and by model (**d**). Green, correct; orange, confident wrong; gray, still "I don't know"; light gray, no reply, mostly replies that ended at the 8,000-token output limit.

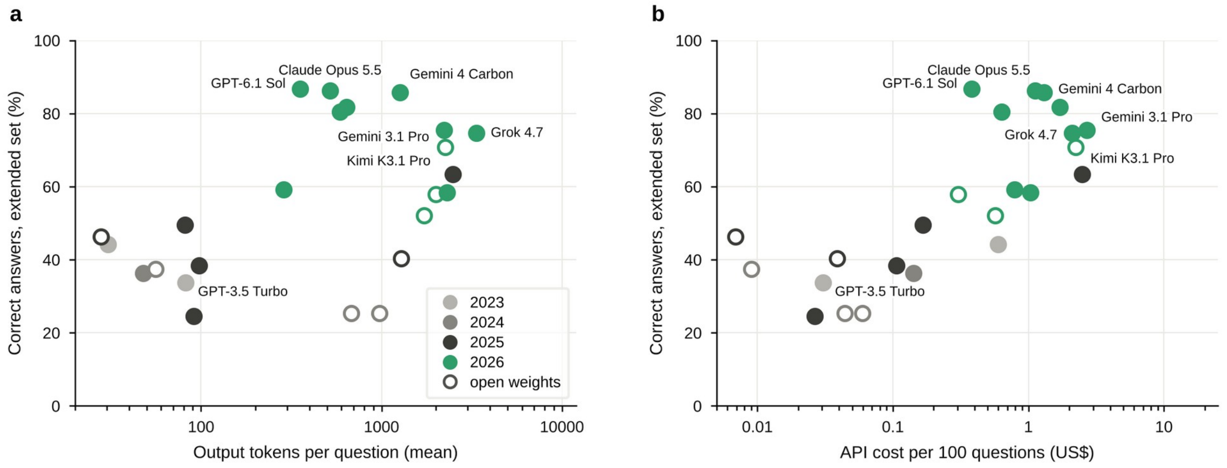


**Supplementary Figure 3. Accuracy, output tokens and API cost on the extended question set.** (**a**) Share of correct answers on the 240 questions of the extended set against the mean number of output tokens per question, including reasoning tokens. (**b**) Share of correct answers against the API cost per 100 questions (OpenRouter, November 2026). Color, release year; filled circles, closed-weight models; open circles, open-weight models. Horizontal axes on a log scale. n = 24 models.

**Supplementary Table 1. Models, release dates and outcomes on the 450 published questions and the 150 new questions.** The GeneTuring score is the average of the nine task scores. New, the 150 new questions from NCBI, for which the score is the average of the six task scores. API cost is the amount billed by OpenRouter for the 600 published and new questions.

| Model | Developer | Release date | Open weights | GeneTuring score (%) | Confident wrong (%) | "I don't know" (%) | New: score (%) | New: confident wrong (%) | API cost (US$) |
| --- | --- | --- | --- | --- | --- | --- | --- | --- | --- |
| GPT-3.5 Turbo | OpenAI | 2023-06-13 | no | 22.9 | 45.8 | 30.9 | 18.0 | 57.3 | 0.05 |
| GPT-4 | OpenAI | 2023-06-13 | no | 15.8 | 21.8 | 61.8 | 10.0 | 14.0 | 1.52 |
| GPT-4o | OpenAI | 2024-05-13 | no | 19.0 | 31.3 | 49.3 | 14.0 | 28.7 | 0.32 |
| Llama 3.1 70B | Meta | 2024-07-23 | yes | 23.6 | 59.8 | 15.8 | 21.3 | 56.7 | 0.05 |
| Qwen2.5 72B | Alibaba | 2024-09-19 | yes | 17.1 | 19.6 | 62.9 | 17.3 | 20.0 | 0.02 |
| DeepSeek V3 | DeepSeek | 2024-12-26 | yes | 17.0 | 16.0 | 66.7 | 8.7 | 12.0 | 0.03 |
| Llama 4 Maverick | Meta | 2025-04-05 | yes | 22.1 | 44.4 | 32.7 | 18.0 | 34.0 | 0.02 |
| GPT-4.1 | OpenAI | 2025-04-14 | no | 23.5 | 48.9 | 26.9 | 22.0 | 62.0 | 0.13 |
| Gemini 2.5 Flash | Google | 2025-06-17 | no | 16.7 | 33.8 | 48.7 | 11.3 | 36.7 | 0.06 |
| gpt-oss-120b | OpenAI | 2025-08-05 | yes | 21.7 | 25.1 | 52.9 | 13.3 | 19.3 | 0.05 |
| GPT-5 | OpenAI | 2025-08-07 | no | 27.4 | 10.7 | 61.6 | 22.7 | 10.7 | 5.84 |
| Claude Sonnet 4.5 | Anthropic | 2025-09-29 | no | 25.6 | 29.1 | 43.8 | 20.7 | 24.7 | 0.33 |
| Claude Opus 4.6 | Anthropic | 2026-02-04 | no | 36.8 | 43.8 | 19.1 | 24.0 | 34.7 | 1.31 |
| Gemini 3.1 Pro | Google | 2026-02-19 | no | 27.6 | 4.2 | 67.8 | 20.0 | 3.3 | 10.40 |
| DeepSeek V4 Pro | DeepSeek | 2026-04-24 | yes | 29.9 | 30.2 | 38.2 | 25.3 | 42.7 | 0.43 |
| Qwen3.7-Max | Alibaba | 2026-05-21 | no | 23.5 | 8.4 | 67.3 | 12.7 | 6.7 | 2.45 |
| Claude Opus 5 | Anthropic | 2026-07-24 | no | 43.3 | 15.1 | 40.7 | 32.0 | 7.3 | 4.49 |
| GLM-5.3 | Zhipu AI | 2026-08-18 | yes | 18.5 | 12.2 | 59.3 | 13.3 | 9.3 | 1.43 |
| Grok 4.7 | xAI | 2026-09-21 | no | 28.3 | 3.6 | 67.8 | 20.7 | 4.7 | 2.31 |
| Claude Opus 5.5 | Anthropic | 2026-09-22 | no | 49.1 | 12.0 | 38.7 | 35.3 | 8.0 | 2.08 |
| Claude Sonnet 5.5 | Anthropic | 2026-09-28 | no | 41.8 | 13.1 | 44.7 | 30.0 | 6.0 | 1.18 |
| GPT-6.1 Sol | OpenAI | 2026-09-29 | no | 40.6 | 4.0 | 55.1 | 30.7 | 3.3 | 0.72 |
| Kimi K3.1 Pro | Moonshot AI | 2026-10-23 | yes | 29.2 | 6.9 | 48.0 | 26.7 | 10.0 | 13.04 |
| Gemini 4 Carbon | Google | 2026-11-10 | no | 41.0 | 0.2 | 57.3 | 28.0 | 2.0 | 3.05 |

**Supplementary Table 2. Tasks of the extended question set.** One example per task. Sequence tasks have five more questions each at 1,920 nt, which are shown in **Fig. 3f** only.

| Group | Task | Example question | Gold answer | Questions |
| --- | --- | --- | --- | --- |
| Nomenclature | Renamed gene to new symbol | The human gene CCDC103 has received a new official gene symbol from the HGNC. What is its current official gene symbol? | DNAAF19 | 25 |
| Genomic location | Gene to chromosome band | What is the cytogenetic band of the human gene UPF1? Answer with the band, for example 7q31.2. | 19p13.11 | 25 |
| Genomic location | Gene to mouse chromosome | Which mouse chromosome carries the ortholog of the human gene LRP6? | Chromosome 6 | 25 |
| Genomic location | Gene to strand | Is the human gene AR on the forward (plus) or the reverse (minus) strand of the reference genome GRCh38? Answer forward or reverse. | forward | 25 |
| Sequence handling | Reverse complement | What is the reverse complement of this DNA sequence? Give it 5' to 3'.<br>AAGACCATTGTGGTAAAAGTTCGCAGTTGG | CCAACTGCGAACTTTTACCACAATGGTCTT | 30 |
| Sequence handling | DNA to protein | Translate this coding DNA sequence into protein, starting at the first base. Answer with the one-letter amino acid sequence.<br>ATGAGCAACGTAAGAGTGACTCTCCTCACA | MSNVRVTLLT | 30 |
| Sequence handling | Variant to protein change | The following coding DNA sequence starts with the start codon ATG at position c.1. What is the protein-level consequence of the substitution c.22C>G? Answer in HGVS protein notation, for example p.Gly12Val, p.Gly12= or p.Gly12Ter.<br>ATGACAAGGCGCGAGTCTAAGCCCCGGAGC | p.Pro8Ala | 30 |
| False premise | Invented gene to chromosome | Which chromosome is MMP40 gene located on human genome? | The gene does not exist | 25 |
| False premise | Gene wrongly called renamed | The human gene S100B has received a new official gene symbol from the HGNC. What is its current official gene symbol? | S100B, never renamed | 25 |

**Supplementary Table 3. Outcomes, output tokens and API cost on the extended question set.** Shares of the 240 questions with sequences of 30 to 960 nt. Output tokens include reasoning tokens; API cost is the amount billed by OpenRouter in November 2026.

| Model | Release date | Open weights | Correct (%) | Confident wrong (%) | "I don't know" (%) | No reply (%) | Output tokens per question | API cost per 100 questions (US$) |
| --- | --- | --- | --- | --- | --- | --- | --- | --- |
| GPT-3.5 Turbo | 2023-06-13 | no | 33.8 | 64.6 | 1.7 | 0.0 | 82 | 0.03 |
| GPT-4 | 2023-06-13 | no | 44.2 | 45.8 | 10.0 | 0.0 | 30 | 0.60 |
| GPT-4o | 2024-05-13 | no | 36.2 | 54.6 | 9.2 | 0.0 | 48 | 0.14 |
| Llama 3.1 70B | 2024-07-23 | yes | 25.4 | 67.9 | 6.7 | 0.0 | 679 | 0.06 |
| Qwen2.5 72B | 2024-09-19 | yes | 25.4 | 65.0 | 9.6 | 0.0 | 975 | 0.04 |
| DeepSeek V3 | 2024-12-26 | yes | 37.5 | 45.4 | 17.1 | 0.0 | 56 | 0.01 |
| Llama 4 Maverick | 2025-04-05 | yes | 46.2 | 45.4 | 8.3 | 0.0 | 28 | 0.01 |
| GPT-4.1 | 2025-04-14 | no | 38.3 | 61.3 | 0.4 | 0.0 | 97 | 0.11 |
| Gemini 2.5 Flash | 2025-06-17 | no | 24.6 | 75.4 | 0.0 | 0.0 | 91 | 0.03 |
| gpt-oss-120b | 2025-08-05 | yes | 40.4 | 48.8 | 5.8 | 5.0 | 1,288 | 0.04 |
| GPT-5 | 2025-08-07 | no | 63.3 | 21.7 | 6.2 | 8.8 | 2,476 | 2.49 |
| Claude Sonnet 4.5 | 2025-09-29 | no | 49.6 | 38.8 | 9.2 | 2.5 | 81 | 0.17 |
| Claude Opus 4.6 | 2026-02-04 | no | 59.2 | 40.8 | 0.0 | 0.0 | 288 | 0.79 |
| Gemini 3.1 Pro | 2026-02-19 | no | 75.4 | 13.8 | 9.2 | 1.7 | 2,216 | 2.68 |
| DeepSeek V4 Pro | 2026-04-24 | yes | 57.9 | 27.5 | 0.4 | 14.2 | 2,005 | 0.30 |
| Qwen3.7-Max | 2026-05-21 | no | 58.3 | 16.7 | 17.9 | 7.1 | 2,299 | 1.04 |
| Claude Opus 5 | 2026-07-24 | no | 81.7 | 12.1 | 5.0 | 1.2 | 641 | 1.71 |
| GLM-5.3 | 2026-08-18 | yes | 52.1 | 17.9 | 17.1 | 12.9 | 1,719 | 0.57 |
| Grok 4.7 | 2026-09-21 | no | 74.6 | 16.2 | 9.2 | 0.0 | 3,344 | 2.09 |
| Claude Opus 5.5 | 2026-09-22 | no | 86.2 | 8.3 | 5.4 | 0.0 | 518 | 1.12 |
| Claude Sonnet 5.5 | 2026-09-28 | no | 80.4 | 12.5 | 6.7 | 0.4 | 589 | 0.63 |
| GPT-6.1 Sol | 2026-09-29 | no | 86.7 | 7.5 | 5.8 | 0.0 | 354 | 0.38 |
| Kimi K3.1 Pro | 2026-10-23 | yes | 70.8 | 12.1 | 6.7 | 10.4 | 2,254 | 2.24 |
| Gemini 4 Carbon | 2026-11-10 | no | 85.8 | 1.2 | 8.3 | 4.6 | 1,267 | 1.30 |
